# Cryo-EM maps steer AlphaFold 3 towards accurate models of large assemblies

**DOI:** 10.64898/2026.12.25.776787

**Authors:** Johannes Dopfer, Karen Palacio-Rodriguez, Jan Philipp Kreysing, Martin Beck, Gerhard Hummer

**Affiliations:** Department of Theoretical Biophysics, Max Planck Institute of Biophysics, Max-von-Laue-Straße 3, Frankfurt am Main, 60438, Germany; Department of Molecular Sociology, Max Planck Institute of Biophysics, Max-von-Laue-Straße 3, Frankfurt am Main, 60438, Germany; International Max Planck Research School on Cellular Biophysics, Max Planck Institute of Biophysics, Max-von-Laue-Straße 3, Frankfurt am Main, 60438, Germany; Institute of Biochemistry, Goethe University Frankfurt, Frankfurt am Main, 60438, Germany; Institute of Biophysics, Goethe University Frankfurt, Frankfurt am Main, Germany

**Keywords:** cryo-electron microscopy, protein structure prediction, AlphaFold 3, diffusion models, macromolecular complexes, atomic model building, integrative modelling

## Abstract

Most cellular processes are carried out by large assemblies of proteins and other molecules, whose arrangement determines their function[1, 2]. Cryo-electron microscopy (cryo-EM) images such assemblies as three-dimensional density maps[3, 4], however turning a map into an atomic model remains slow, especially for large assemblies and low-resolution maps[5–7]. AlphaFold 3 predicts single protein chains accurately[8], yet often arranges the chains of large or unfamiliar assemblies wrongly[9–11]. Here we show that the map can steer AlphaFold 3 to the correct arrangement, without retraining. Our method, TandEM, docks rigid parts of the predicted chains into the map, lets AlphaFold 3 complete the assembly under the guidance of the density and returns the model that agrees best with the map. On assemblies unlike those used in development, TandEM returned a correct structure for 80 of 108 protein complexes, against 50 for AlphaFold 3 alone, and matched a network trained on maps. Accurate models thus come within reach for many large assemblies that cryo-EM now resolves.

## 1 Main

Proteins orchestrate complex processes inside living cells. They form assemblies whose parts move relative to one another as they work, and the arrangement of the parts shows which state a molecular machine is in[2, 12]. The ATPase VCP raises the N-terminal domains of its subunits when it binds ATP and lowers them after hydrolysis[13]; the chaperonin TRiC binds its cofactor PDCD5 when its ring is open, but not when it is closed[14]; and copies of the HIV-1 capsid protein CA assemble into a cone that cracks the nuclear pore as it enters the nucleus[15, 16]. Seeing such arrangements requires imaging the whole assembly, which cryo-EM does for purified complexes and cryo-electron tomography (cryo-ET) inside cells[4, 17, 18].

At the resolutions typical of large assemblies a map does not resolve individual atoms, and building an atomic structure into it takes manual work and expertise[5] with programs such as Coot[19] and Phenix[20]. Machine learning automates this at high resolution[5, 21], but the tools were trained mostly on maps better than 4 Å [7], and complexes of more than ten chains remain hard to model, more so at lower resolution[6]. Structure prediction supplies atoms without a map. AlphaFold 3 (AF3), the latest of the AlphaFold models[22, 23], predicts complexes of proteins, nucleic acids, small molecules and ions together[8], but large assemblies remain difficult[10]: on complexes of 10–30 chains, it returned an acceptable top-ranked model for 55% and could not run 27 of 172[9]. Its predictions are also less accurate for targets unlike those seen in training[11, 24], tend to show one conformation where a protein adopts several[8, 25, 26], and, even when confident, can differ from experimental maps in the orientation of domains[27]. A predictor is often right about the chains but wrong about their arrangement, whereas a map shows the arrangement but not the atoms; integrative modelling has combined the two, for instance for the scaffold of the human nuclear pore [28].

Two approaches bring the map into the predictor itself. The first trains a network to read the map: CryoZeta builds on Protenix[7, 29] and CryoACE on Boltz-1[30, 31], both open alternatives to AF3, which is released without training code[32]. The second steers a trained network with the map at inference time, as CryoBoltz does for Boltz-1[33], experiment-guided AF3 and EmbedOpt for Protenix[26, 34] and ROCKET for AlphaFold2[35]. None of them steers AF3 with its released weights. Each was shown on single chains or complexes of a few chains, on ten or fewer experimental maps, and two used the deposited structure to mask the map or to choose the reported model [26, 33]. Whether a map can steer AF3 to the arrangement of a large assembly, without reference to a known structure, has not been shown. Here we investigate whether it can, with the weights of AF3 as released. We describe our method, TandEM (Fig. 1), and test it systematically on 156 complexes unrelated to the development data.

**Fig. 1.**
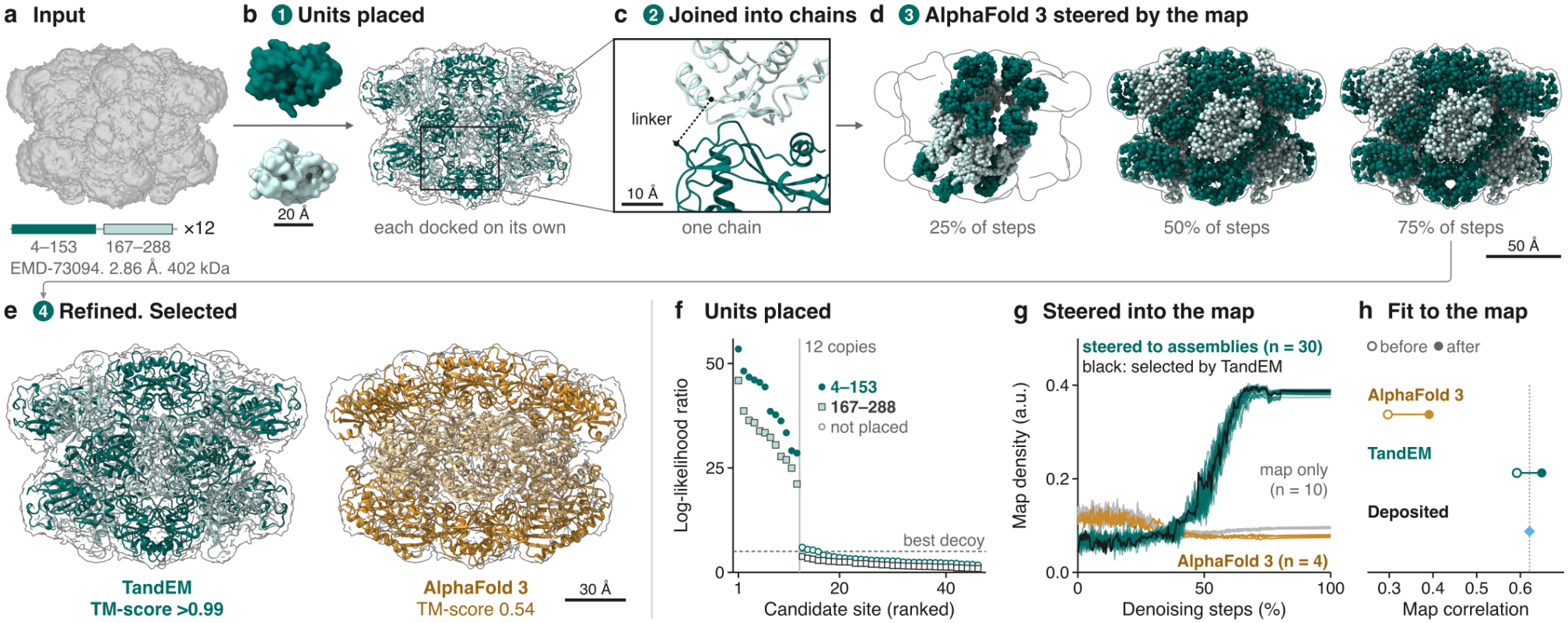
TandEM docks parts of an AlphaFold 3 prediction into the map and lets AlphaFold 3 complete the structure under the map’s guidance. One TandEM run on a CbCash dodecamer (EMD-73094, 2.86Å; development data) from a protein family absent from AlphaFold 3’s training data; of three seeds, the one fitting the map best. **a**, The input: the map and one sequence in 12 copies, with the two rigid units cut from AlphaFold 3’s unguided prediction (residues 4–153, dark teal; 167–288, light teal). **b**, Stage 1: each unit (left) is docked into the map on its own; right, the 24 placed copies. **c**, Stage 2: the top-ranked hypothesis joins the units into 12 chains; close-up of one chain, its linker dotted. **d**, Stage 3: the sample that became the returned model, at 25%, 50% and 75% of the 200 denoising steps (C*α* atoms coloured as in **a**; outline, the map). **e**, Stage 4: the returned model after refinement, beside AlphaFold 3’s best map fit after the same refinement (“AlphaFold 3, best map fit, refined”); TM-scores against the deposited model (9YLV). **f**, Docking score of each unit’s candidate sites by rank; filled, the 12 placed copies; dashed line, the best site of either unit’s mirror image (decoy). **g**, Mean map density at the atoms of each of the run’s 44 samples during denoising: 30 steered towards one of three hypotheses (teal; black, the sample of the returned model), 10 steered by the density alone (grey) and 4 unguided controls (ochre). **h**, Correlation with the map before (open) and after (filled) refinement; diamond and dotted line, the deposited model.

### 1.1 How a cryo-EM map steers AlphaFold 3

The shortcomings above suggest a division of labour: the map decides how the chains are arranged, and AF3 decides how each chain is built. AF3 is released without training code, hence it cannot directly be trained to read maps. TandEM instead uses the map to steer the diffusion sampler with which AF3 builds a structure by refining random noise over 200 denoising steps. A map alone is a weak guide, as the example below shows. TandEM therefore works in three steps, which we call *dock* (stages 0–2 of Methods), *diffuse* (stage 3) and *decide* (stage 4).

To dock, TandEM cuts each predicted chain into rigid units, such as domains, where AF3’s unguided samples flex, and docks each unit into the map on its own, which does not require knowing how the units are arranged. A search then joins the placed units into several hypotheses for the whole assembly (Fig. 1b,c). To diffuse, AF3 completes each hypothesis: its sampler is steered towards the docked units and the density, so that AF3 builds what docking could not place, such as linkers, loops and missing units, in the context of the whole assembly (Fig. 1d). To decide, TandEM refines the completed models and returns the one that agrees best with the map; no reference structure is needed to choose it (Fig. 1e).

We followed one run on a complex that AF3 alone assembles wrongly: a CbCash dodecamer (EMD-73094, 2.86 Å; 12 chains) from a protein family that AF3 had not seen in training (Fig. 1a). For both rigid units cut from AF3’s predicted chain, the twelve best sites scored far above the best site found for a decoy, the unit’s mirror image, whereas the thirteenth scored close to it, therefore all twelve copies were selected by the map (Fig. 1b,f). The search joined the 24 docked units into 12 chains (Fig. 1c). The steering took effect in the part of the schedule in which AF3 settles the arrangement of the chains: there the density at the model’s atoms rose, whereas it stayed low in samples guided by the density alone and in unguided samples (Fig. 1d,g). The returned model matched the deposited structure (TM-score, a measure of structural similarity that is 1 for identical structures, above 0.99) and correlated with the whole map at 0.65, against 0.62 for the deposited model (9YLV). AF3’s top-ranked model arranged the chains wrongly (TM-score 0.36), and even its best-fitting sample, refined the same way, reached only 0.54 (Fig. 1e,h). Across three seeds, TandEM’s model matched the deposited structure each time (TM-score 0.998–0.999) and AF3’s top-ranked model never did (0.20–0.42).

### 1.2 TandEM extends AlphaFold 3’s reach

We developed TandEM on 287 maps and tested it on maps of 156 complexes, none from a protein family used during development, with the test set fixed before any run on it (Fig. 2a, Methods). Unless stated otherwise, results refer to its 108 protein complexes: 96 at 2.5–4.5 Å resolution, each from a different family, and 12 at 4.5–8 Å. We compared TandEM with AF3’s top-ranked model from the same inputs and number of samples, rigidly fitted into the map, which is the model an AF3 user would choose as a starting point. A complex counts as correct when, on at least two of three seeds, the TM-score is at least 0.8 and every modelled interface has a DockQ, a measure of interface accuracy, of at least 0.49.

**Fig. 2.**
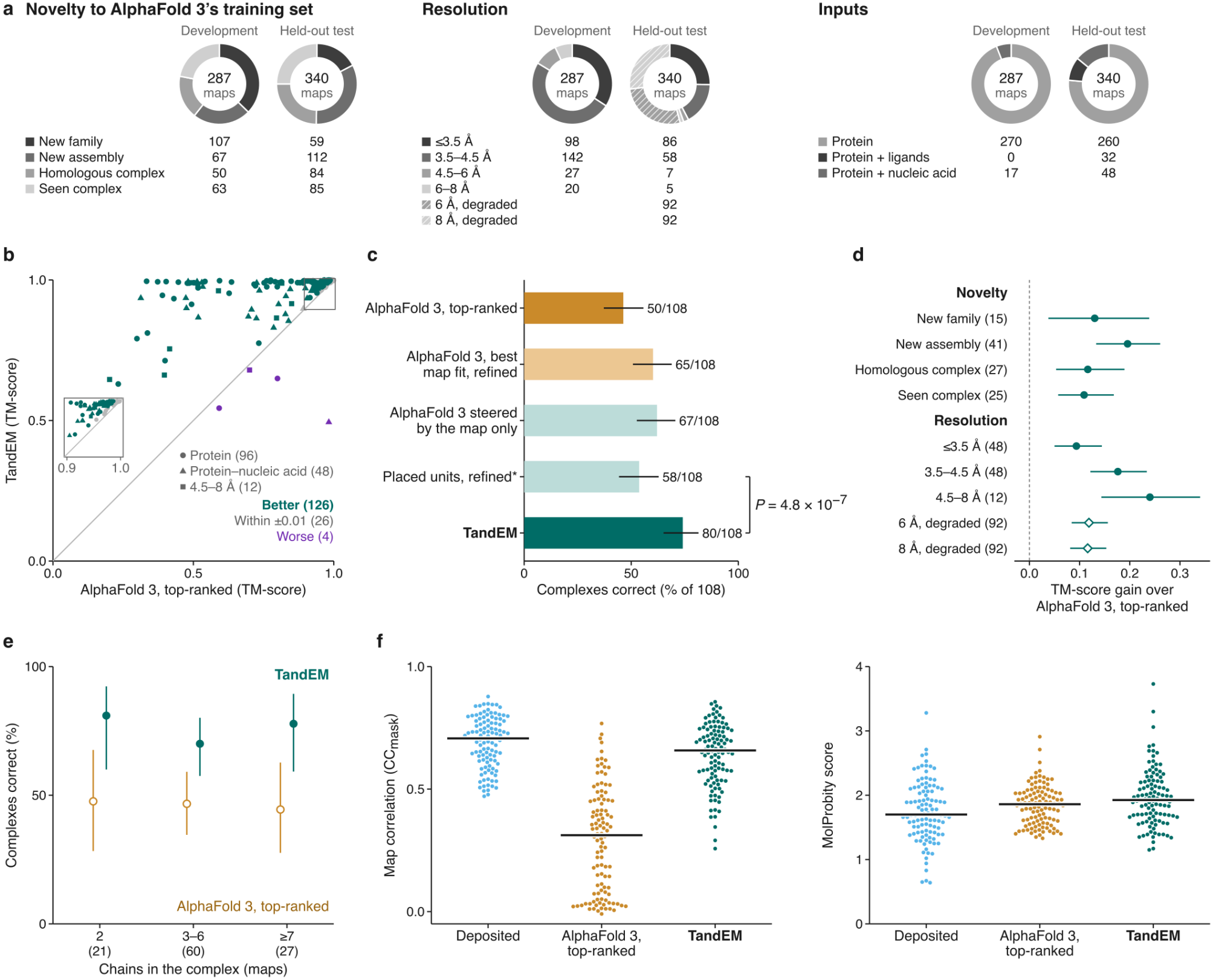
Accuracy on the test set. **a**, The 287 maps TandEM was developed on and the 340 test maps of 156 complexes, by novelty relative to AlphaFold 3’s training data, resolution and inputs (Methods). Hatched, 92 protein test maps degraded to 6 and to 8Å (no new complexes). **b**, TM-score of TandEM’s model against that of AlphaFold 3’s top-ranked model (as in Fig. 1e) for the 156 test complexes. Circles, protein maps at 2.5–4.5Å; triangles, protein–nucleic acid maps (TM-score over both polymers); squares, protein maps at 4.5–8Å. Teal, TandEM better by at least 0.01; violet, worse by at least 0.01; grey, in between. Inset, 0.9–1.0 enlarged. **c**–**f**, The 108 protein test maps with unaltered density. **c**, Complexes correct: TM-score at least 0.8 and DockQ at least 0.49 at every deposited interface, on at least two of three seeds. Baselines from the same inputs (Methods); asterisk, the strongest (highest mean TM-score); bracket, two-sided exact McNemar test against it. **d**, Mean gain in TM-score over AlphaFold 3’s top-ranked model by novelty (maps of **c**) and by resolution; open diamonds, the degraded maps of **a**; maps in brackets. **e**, Complexes correct by number of chains; maps in brackets. **f**, Map correlation (CC_mask_) and MolProbity score; points, maps; bars, medians. TM-scores and the values in **f** are medians over three seeds. Error bars: **c, e**, Wilson 95% confidence intervals; **d**, 95% bootstrap intervals over maps.

TandEM returned a correct model for 80 of the 108 complexes, and AF3 for 50 (Fig. 2c; examples in Fig. 3a). TandEM corrected 30 of the 58 complexes that AF3 modelled incorrectly and lost none that AF3 modelled correctly (exact McNemar test, *P* = 1.9 *×* 10^*−*9^). Over all 156 test complexes, its model was more accurate than AF3’s on 126 and less accurate on 4 (Fig. 2b). The gain tended to be largest for new assemblies of known proteins and at 4.5–8 Å, and it held for large assemblies: TandEM was correct on 21 of 27 complexes of seven or more chains, against 12 for AF3 (Fig. 2d,e and 3b,c).

**Fig. 3.**
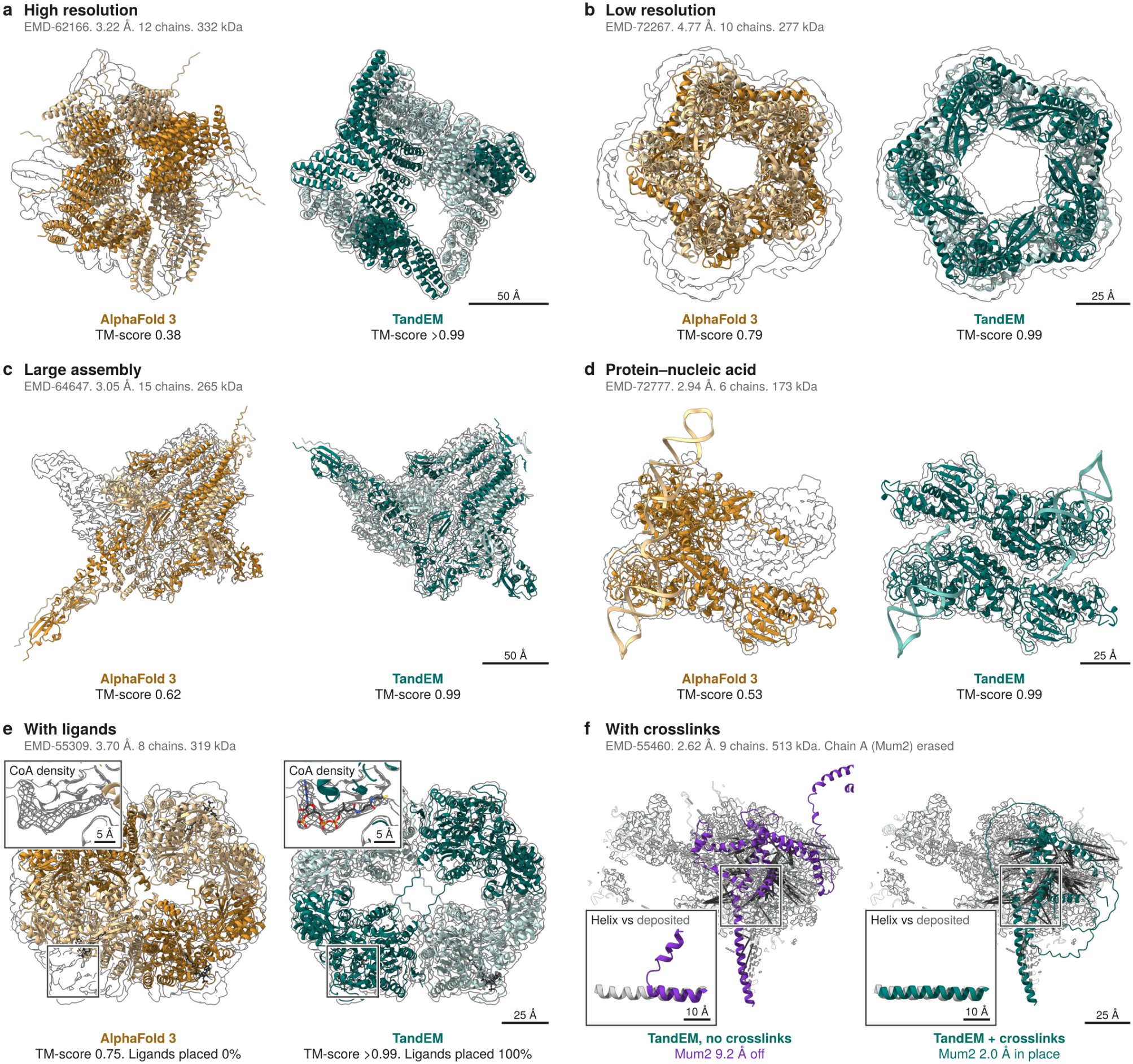
Examples from the test set. AlphaFold 3’s top-ranked model (ochre) beside TandEM’s model (teal), in the map (outline); alternate chains lighter. For each method, the model of the seed fitting the map best (highest CC_mask_) is shown, with its TM-score. Examples were chosen for illustration among the wins, maps on which TandEM is correct and AlphaFold 3 is not (Fig. 2c). Typical gain, the median TM-score gain over a category’s wins. **a**, Protein maps at 2.5–3.5Å: 9 wins among 48; typical gain 0.22. **b**, Protein maps at 4.5–8 Å as deposited (4 wins among 12) and degraded to 8Å (22 among 92); typical gain 0.23. **c**, Seven or more chains, or 3,000–5,000 residues: 12 wins among 35; typical gain 0.24. **d**, Protein–nucleic acid maps: 9 wins among 48; typical gain 0.05; palest tones, nucleic acids. **e**, Protein maps run with their ligands (sticks): 9 wins among 31, a win meaning that TandEM placed at least half of the ligands and AlphaFold 3 did not. Insets, a coenzyme A site, map as mesh. **f**, Crosslink test: the density of Mum2 was erased from the map of the yeast m^6^A writer complex, and TandEM ran without and with crosslinks. Violet, Mum2 more than 5Å from its deposited position (C*α* r.m.s.d. in place); grey, the other chains; lines, Mum2’s crosslinks to them. Over 20 erased maps of five complexes, crosslinks placed three chains missed without them and lost one; decoy crosslinks, their second ends moved at random, also placed two of the three, but not Mum2.

Both parts of the method contribute to the gain. Docking and the assembly search alone, refined without completion by AF3, reached the highest mean TM-score of four baselines (0.906) but were correct on only 58 complexes, and AF3 steered by the density alone on 67 (Fig. 2c). TandEM was correct on every complex on which any baseline was correct, and on 22 more than the strongest (80 against 58; *P* = 4.8 *×* 10^*−*7^), and it was more accurate in every stratum of resolution, novelty, symmetry, size and membrane.

### 1.3 Comparison to published methods

We ran five published methods with their released code (Methods): CryoZeta[7], built on Protenix and trained on maps; CryoBoltz [33] and guided AF3[26], which steer Boltz-1 and Protenix with the map; DiffModeler[6], which fits predicted chains into the map; and ModelAngelo[5], which builds models from map and sequence. None was given the deposited model. CryoBoltz and guided AF3 ran on the 53 inputs of up to 2,200 tokens, the size limit CryoBoltz’s authors state. On the maps that each could run, TandEM returned more correct complexes than CryoBoltz (43 against 25 of 53), guided AF3 (43 against 4), DiffModeler (80 against 50 of 108) and ModelAngelo (75 against 50 of 96). Guided AF3 was not informed about chain placement by the deposited model, leading to the decline in performance over the published approach. CryoZeta came closest, with 75 correct complexes against TandEM’s 80 of 108; of the 33 it did not model correctly, six were runs its released code did not finish. On the 82 maps at 2.5–4.5 Å released after CryoZeta’s training cutoff, TandEM was correct on 64 and CryoZeta on 61, a difference that was not significant. TandEM was at least as accurate in TM-score at a non-inferiority margin of 0.02, although TandEM’s network was never trained on maps.

### 1.4 Reproducible models that flag failures

TandEM’s refinement fitted little noise: models built in one half map fitted the other half almost as well as their own, with a gap in map correlation (CC_mask_) only 0.008 larger than the deposited model’s, and models built from half the data stayed close in accuracy to those built in the full map. All three seeds were correct on 74 maps and none on 23, and the seeds differed by 0.021 in TM-score on average, less than for any baseline.

TandEM’s output additionally shows how far to trust it. A run-level agreement confidence, computed from the run’s own files and tuned on development maps only, detected runs with a TM-score below 0.8 with an area under the receiver operating characteristic curve (AUC) of 0.885 (95% confidence interval 0.76–0.98). A per-residue probability that the C*α* lies within 3 Å of its true position separated placed from misplaced residues better than AF3’s pLDDT (mean AUC 0.912 against 0.843).

TandEM’s models fitted the maps far better than AF3’s (median CC_mask_ 0.658 against 0.312), though less well than the deposited models (0.707), kept geometry close to AF3’s own (median MolProbity score 1.93 against 1.86; deposited, 1.70) and had about half as many clashes between chains as AF3’s (Fig. 2f). A run took a median of 1.6 GPU hours, 5.5% more than AF3 with the same 44 samples, and 1.6 hours of wall-clock time on the node’s CPUs after sampling.

### 1.5 Model limitations

TandEM’s advantage held as map quality fell. With 92 test maps degraded to 6 and 8 Å, the gain over the strongest baseline was not detectably smaller than at native resolution, and TandEM remained correct on 70 and 68 of the 92 complexes, against 74 at native resolution (Fig. 3b). On the 12 maps deposited at 4.5–8 Å, it was correct on 5, against 6 for CryoZeta, 3 for the strongest baseline, 2 for DiffModeler and 1 for AF3.

The gain was smaller for nucleic acids and ligands. On 48 protein–nucleic acid maps, TandEM was more accurate than AF3’s best-fitting model after refinement (TM-score higher by 0.039, 95% confidence interval 0.001–0.079; Fig. 3d), but CryoZeta was correct on 23 of these complexes, against 10 for TandEM. TandEM places nucleic acids with the map but takes their base register from AF3. On 31 protein maps rerun with their ligands, the protein models were as accurate as without them. Per map, a mean 80% of the ligands lay in their pockets with TandEM, against 75% for AF3’s best map fit, refined (the comparison; not significant, *P* = 0.38) and 73% for its top-ranked model (Fig. 3e). Adding crosslinks to the guidance helped in single cases but not consistently: on 20 maps of five complexes, each with the density of one crosslinked chain erased, crosslinks placed three of these chains that TandEM missed without them and lost one, and decoy crosslinks reproduced two of the three gains (Fig. 3f).

## 2 Discussion

A cryo-EM map shows how the domains of a complex are arranged, and AF3 predicts how each domain is built. TandEM joins the two without retraining: the map places AF3’s own domains, AF3 completes the assembly around them, and the map chooses the result. On a test set, this corrected half of AF3’s failures, lost none of its successes and, on protein complexes, matched a network trained on maps. Because only the sampler changes, the same steering could serve other diffusion-based predictors whose weights are released.

However, conformational switches that AF3 never samples can stay hidden, as TandEM splits a unit wherever AF3’s samples flex. Sampling AF3’s conformers more exhaustively, for instance by subsampling or clustering the multiple sequence alignment [25, 36], could expose more hinges and allow the map to enrich the placement of more units. The framework is interpretable and extendable to other sources of information, such as crosslinking data. Nucleic acids and ligands are currently placed by the map, but their register and pose are derived from AF3; docking nucleic acids together with the proteins that bind them and pulling ligands into the density during sampling would let the map decide these too.

Cryo-ET now images assemblies where they work, inside cells, at resolutions at which building a model manually is hardest. With the map steering a predictor, many more of these maps could yield complete models, a step towards determining structures in situ at higher throughput.

## 3 Methods

### 3.1 Overview

The inputs are the sequences of a complex with their copy numbers (proteins, and optionally nucleic acids and ligands), a cryo-EM map and the map’s stated resolution *d*. TandEM returns one model with an estimate of how reliable each residue is. It runs AlphaFold 3 (AF3, v3.0.4) with its released weights [8]; no weights are trained or fine-tuned, and only the function that runs the diffusion sampler is replaced. A run draws 44 samples of AF3 in five stages. Four unguided samples, the controls, come first, and the one that fits the map best supplies rigid units (stage 0). Each unit is docked into the map on its own, without reference to AF3’s arrangement, and each candidate site receives a calibrated probability *P* of being a true site (stage 1). A search over the docked sites proposes complete assemblies, each scored by the *P* of its sites, the fit of the linkers between its units and the agreement with AF3’s arrangement, among other terms (stage 2). AF3 then samples the complex 40 more times while its sampler is steered towards the map by a density pull, which moves each residue along the gradient of the correlation between a model of C*α* beads and the map, both blurred alike, and, in most of these samples, towards the units of one assembly (stage 3). The best samples are refined into the map, and one model is returned, chosen by its fit to the map without any reference structure (stage 4).

Each residue of the returned model is reported with its origin (docked in stages 1–2 or built by AF3), *P* , pLDDT, Q-score [37], local correlation, a map-support flag, and an estimated probability that its C*α* lies within 3 Å of its true position. This probability is a logistic function of local correlation and pLDDT, fitted on development runs of TandEM as tested. The reports change neither the model nor the choice.

### 3.2 Nucleic acids, ligands and further inputs

Nucleic acids and ligands were developed on fewer maps than protein and are tested on their own sets, with their own tests (below). Nucleic acids are guided like amino acids, with three beads per nucleotide, but are not docked, since a duplex in the wrong register fits a map about as well as the right one. AF3 builds them, the pull places them, and their base register is AF3’s. Ligands are built by AF3 with the polymers; the pull does not move them, and they enter refinement and a per-ligand report. Two optional inputs add evidence. Hand-placed anchors mark where a unit lies that stage 1 missed; they add a local docking search and a term of the assembly score. Crosslinks from mass spectrometry add a term of the assembly score and a restraint during sampling. They are tested on five complexes from whose maps the density of crosslinked chains is erased, one chain at a time (Fig. 3f).

### 3.3 Development data

Every design choice and constant was set on a development set of 287 maps at 2.4–7.7 Å: 270 protein maps and 17 protein–nucleic acid maps. Fourteen protein maps of seven large complexes, each in two states, were selected at the start of development; the other 256 protein maps were drawn from the curated pool by the rules of the test set. A final tuning study split the protein maps by family into 219 tuning maps, 48 of which were used to vary each constant alone, and 48 validation maps, on which one combined configuration is validated once; three maps that share a family with a validation map were left out.

### 3.4 Test set

The test set holds 156 complexes: 96 protein maps at 2.5–4.5 Å, each from a different family of complexes, 48 protein–nucleic acid maps at 2.5–4.5 Å, drawn separately, and 12 protein maps at 4.5–8 Å. Each set was frozen before the method was finalised and before any run on it. Two PDB entries are linked when the RCSB sequence clusters at 30% identity that they share make up at least half of the protein mass of both, with antibodies, nanobodies, and similar constructs left out, and a family collects all entries joined by such links; all complexes of a GPCR with the G_s_ heterotrimer, for example, form one family. No test family is used in, or related to, the development data. Each entry is assigned a novelty tier relative to AF3’s training data (PDB entries released by 30 September 2021) from MMseqs2 [38] alignments weighted by residues and copies: new family, new assembly, homologous complex or seen complex. The maps at 2.5–4.5 Å were drawn at random within cells of resolution and tier, preferring entries released from 1 July 2025, which postdate the training data of the most recent compared method. The 12 maps at 4.5–8 Å are one map per family from the 52 families eligible at that resolution, with a deposited-model CC_mask_ of at least 0.53 in place of the Q-score check (the other families yielded no map that passed it); with 12 maps, their own results are descriptive, and they are tested pooled with the 96 (below). The 31 protein maps with scored ligands whose input, ligands included, fits AF3’s largest default size bucket (5,120 tokens) are run a second time with their ligands, and the protein maps at 2.5–4.5 Å are also degraded to 6 and 8 Å by adding noise with the half maps’ own spectrum, giving 92 maps at each resolution; the test thus comprises 340 maps of the 156 complexes. The inputs are the deposited sequences with the copy numbers of the biological assembly, the map with its stated resolution, boxed around the particle at the recommended contour, and the multiple sequence alignments and templates of AF3’s data pipeline, with templates cut off at 30 September 2021 or the day before the entry’s release, whichever is earlier.

### 3.5 Baselines and compared methods

Every map was also run with stock AF3 on the same inputs and with the same number of samples (44). The stock run gives two baselines: AF3’s top-ranked sample, rigidly fitted into the map and not refined (B1, “AlphaFold 3, top-ranked” in the figures), and the three stock samples that fit the map best, refined and selected as TandEM’s models are (B2, “AlphaFold 3, best map fit, refined”). The figures compare TandEM with B1, the model a user of AF3 would take, unless they name another arm. Two arms isolate parts of the method: the stage-2 assemblies refined directly, without completion by AF3 (B3, “placed units, refined”), and density guidance without the assembly search (B5, “AlphaFold 3 steered by the map only”). Five published methods, CryoBoltz [33], CryoZeta [7], guided AF3 [26], DiffModeler [6] and ModelAngelo [5], were run with their released code at pinned versions on the maps at 2.5–4.5 Å, CryoBoltz and guided AF3 only on inputs of up to 2,200 tokens (the limit CryoBoltz’s authors state; for guided AF3, whose published maps are smaller, our choice), and CryoZeta and DiffModeler also on those at 4.5–8 Å. No method received the deposited model. Guided AF3’s published runs use it for the density mask and for per-chain alignment and optimal transport; we took the mask from the map (density above the depositor’s contour, dilated by 2.1 Å and filled to its convex hull) and ran one rigid alignment and one optimal-transport term over the whole complex, because the per-chain terms have no counterpart without the deposited chains. Each method was scored on the model its own code selects. TandEM, the stock run and B5 were run with three seeds, the published methods with one.

### 3.6 Evaluation and statistics

Models were compared with the deposited structure by the multimer TM-score of US-align [39] (v.20261012), DockQ [40, 41] per interface (v.2.1.3), lDDT [42] and chain-matched C*α* r.m.s.d. A map counts as correct when, on at least two of three seeds, its TM-score is at least 0.8 and every deposited interface with at least 10 residue contacts (heavy atoms within 5 Å) has a DockQ of at least 0.49. Map fit and geometry are reported with the programs that wwPDB validation uses: CC_mask_ from phenix.map_correlations [20], with every atom at a B-factor of 30 Å^2^ because TandEM’s B column holds pLDDT, and the MolProbity score, which combines clashscore, the share of residues outside favoured Ramachandran regions and rotamer outliers, from phenix.molprobity [43]. The evaluation suite’s own measures of map agreement and geometry, among them the Q-score relative to its expectation at the map’s resolution and chirality outliers [44], are reported beside them. Nucleic acids are also scored by their r.m.s.d. in place, lDDT and protein–nucleic acid DockQ, ligands by BiSyRMSD and LDDT-PLI from OpenStructure [45, 46] and by their r.m.s.d. in place. A ligand is placed when both its BiSyRMSD and its r.m.s.d. in place are at most 2 Å.

The family is the unit of analysis, and each map’s value is the median over its three seeds. The primary test compares TandEM’s per-family TM-score with that of the strongest baseline, whichever of B1, B2, B3 and B5 has the highest mean, determined before TandEM was scored, by a two-sided Wilcoxon signed-rank test. Differences are reported as means with 95% bootstrap intervals over families, and secondary tests are corrected by Holm’s method within their set or tested in a fixed sequence. A run cut by the 24 h job limit was resumed from its saved model calls until it finished; a run that crashed is scored on its top-ranked unguided control, or as TM-score 0 if there is none. A published method’s run cut by the limit was relaunched once with 48 h and counted as a failure if it did not finish. The 12 protein maps at 4.5–8 Å extend the test set to lower resolution. They were drawn by the same procedure before any run on them, but are too few to be tested on their own (the analysis plan asked for at least 15). Fig. 2 pools them with the 96 at 2.5–4.5 Å: the 108 protein maps with unaltered density, each from a different family. On these, TandEM is compared with the strongest baseline, again B3, by the primary test’s procedure, and its correct complexes by an exact McNemar test. The analysis plan tested the two sets separately. Comparisons with B1 and results by stratum are descriptive: proportions carry Wilson 95% intervals, paired counts of correct maps are compared by exact McNemar tests, and mean gains carry 95% bootstrap intervals over maps (10,000 resamples).

## 4 Acknowledgements

We thank the Max Planck Society for its support and the Max Planck Computing and Data Facility for computational resources and services. In this work, we used generative AI tools for optimising written code and generating new modules. The manuscript has been written by the authors and afterwards been polished using AI. Everything generated by an AI was double checked, and we take responsibility for the final content of this work.

## References

[1] Alberts, B. The cell as a collection of protein machines: preparing the next generation of molecular biologists. Cell 92, 291–294 (1998). 10.1016/s0092-8674(00)80922-8.

[2] Robinson, C. V., Sali, A. & Baumeister, W. The molecular sociology of the cell. Nature 450, 973–982 (2007). 10.1038/nature06523.

[3] Cheng, Y., Grigorieff, N., Penczek, P. A. & Walz, T. A primer to single-particle cryo-electron microscopy. Cell 161, 438–449 (2015). 10.1016/j.cell.2015.03.050.

[4] Nogales, E. The development of cryo-EM into a mainstream structural biology technique. Nat. Methods 13, 24–27 (2016). 10.1038/nmeth.3694.

[5] Jamali, K. et al. Automated model building and protein identification in cryo-EM maps. Nature 628, 450–457 (2024). 10.1038/s41586-024-07215-4.

[6] Wang, X., Zhu, H., Terashi, G., Taluja, M. & Kihara, D. DiffModeler: large macromolecular structure modeling for cryo-EM maps using a diffusion model. Nat. Methods 21, 2307–2317 (2024). 10.1038/s41592-024-02479-0.

[7] Zhang, Z. et al. Accurate macromolecular complex modeling for cryo-EM with CryoZeta. Preprint at bioRxiv 10.64898/2026.02.13.705846 (2026).

[8] Abramson, J. et al. Accurate structure prediction of biomolecular interactions with AlphaFold 3. Nature 630, 493–500 (2024). 10.1038/s41586-024-07487-w.

[9] Yao, X., Ya, Y., Li, H. & Huang, S.-Y. HDOCK-Multimer: improved structure prediction of large protein complexes by integrating docking and combinatorial assembly. Nat. Comput. Sci. 6, 1208–1222 (2026). 10.1038/s43588-026-01062-1.

[10] Zhang, J. et al. Assessment of protein complex predictions in CASP16: are we making progress? Proteins 94, 106–130 (2026). 10.1002/prot.70068.

[11] Xu, S. et al. Benchmarking all-atom biomolecular structure prediction with FoldBench. Nat. Commun. 17, 442 (2026). 10.1038/s41467-025-67127-3.

[12] Marsh, J. A. & Teichmann, S. A. Structure, dynamics, assembly, and evolution of protein complexes. Annu. Rev. Biochem. 84, 551–575 (2015). 10.1146/annurev-biochem-060614-034142.

[13] Banerjee, S. et al. 2.3 Å resolution cryo-EM structure of human p97 and mechanism of allosteric inhibition. Science 351, 871–875 (2016). 10.1126/science.aad7974.

[14] Xing, H. et al. In situ analysis reveals the TRiC duty cycle and PDCD5 as an open-state cofactor. Nature 637, 983–990 (2025). 10.1038/s41586-024-08321-z.

[15] Mattei, S., Glass, B., Hagen, W. J. H., Kräusslich, H.-G. & Briggs, J. A. G. The structure and flexibility of conical HIV-1 capsids determined within intact virions. Science 354, 1434–1437 (2016). 10.1126/science.aah4972.

[16] Kreysing, J. P. et al. Passage of the HIV capsid cracks the nuclear pore. Cell 188, 930–943.e21 (2025). 10.1016/j.cell.2024.12.008.

[17] Zimmerli, C. E. et al. Nuclear pores dilate and constrict in cellulo. Science 374, eabd9776 (2021). 10.1126/science.abd9776.

[18] Schuller, A. P. et al. The cellular environment shapes the nuclear pore complex architecture. Nature 598, 667–671 (2021). 10.1038/s41586-021-03985-3.

[19] Emsley, P., Lohkamp, B., Scott, W. G. & Cowtan, K. Features and development of Coot. Acta Crystallogr. D Biol. Crystallogr. 66, 486–501 (2010). 10.1107/S0907444910007493.

[20] Liebschner, D. et al. Macromolecular structure determination using X-rays, neutrons and electrons: recent developments in Phenix. Acta Crystallogr. D Struct. Biol. 75, 861–877 (2019). 10.1107/S2059798319011471.

[21] Terashi, G., Wang, X., Prasad, D., Nakamura, T. & Kihara, D. DeepMainmast: integrated protocol of protein structure modeling for cryo-EM with deep learning and structure prediction. Nat. Methods 21, 122–131 (2024). 10.1038/s41592-023-02099-0.

[22] Jumper, J. et al. Highly accurate protein structure prediction with AlphaFold. Nature 596, 583–589 (2021). 10.1038/s41586-021-03819-2.

[23] Evans, R. et al. Protein complex prediction with AlphaFold-Multimer. Preprint at bioRxiv 10.1101/2021.10.04.463034 (2021).

[24] Škrinjar, P. et al. Evaluating generalization in protein-ligand cofolding methods. Nat. Struct. Mol. Biol. 33, 782–794 (2026). 10.1038/s41594-026-01797-5.

[25] del Alamo, D., Sala, D., Mchaourab, H. S. & Meiler, J. Sampling alternative conformational states of transporters and receptors with AlphaFold2. eLife 11, e75751 (2022). 10.7554/eLife.75751.

[26] Maddipatla, A. et al. Experiment-guided AlphaFold3 resolves measurement-consistent protein ensembles. Nat. Biotechnol. (2026). 10.1038/s41587-026-03166-5.

[27] Terwilliger, T. C. et al. AlphaFold predictions are valuable hypotheses and accelerate but do not replace experimental structure determination. Nat. Methods 21, 110–116 (2024). 10.1038/s41592-023-02087-4.

[28] Mosalaganti, S. et al. AI-based structure prediction empowers integrative structural analysis of human nuclear pores. Science 376, eabm9506 (2022). 10.1126/science.abm9506.

[29] Chen, X. et al. Protenix: advancing structure prediction through a comprehensive AlphaFold3 reproduction. Preprint at bioRxiv 10.1101/2025.01.08.631967 (2025).

[30] Wohlwend, J. et al. Boltz-1: democratizing biomolecular interaction modeling. Preprint at bioRxiv 10.1101/2024.11.19.624167 (2024).

[31] Li, M. et al. CryoACE: an atom-centric framework for accurate and automated model building in cryo-EM. Proc. Mach. Learn. Res. 306 (2026). Preprint at arXiv 10.48550/arXiv.2606.31332.

[32] Google DeepMind. AlphaFold 3: inference pipeline and model parameters terms of use. https://github.com/google-deepmind/alphafold3 (2026). Commit 5870e09, accessed 20 November 2026.

[33] Raghu, R., Levy, A., Wetzstein, G. & Zhong, E. D. Multiscale guidance of protein structure prediction with heterogeneous cryo-EM data. Adv. Neural Inf. Process. Syst. 38, 11329–11357 (2025). 10.52202/085713-0344.

[34] Li, M., Han, J., Cossio, P. & Wu, L. Robust inference-time steering of protein diffusion models via embedding optimization. Preprint at arXiv 10.48550/arXiv.2602.05285 (2026).

[35] Fadini, A. et al. AlphaFold as a prior: experimental structure determination conditioned on a pretrained neural network. Nat. Methods 23, 785–795 (2026). 10.1038/s41592-026-03047-4.

[36] Wayment-Steele, H. K. et al. Predicting multiple conformations via sequence clustering and AlphaFold2. Nature 625, 832–839 (2024). 10.1038/s41586-023-06832-9.

[37] Pintilie, G. et al. Measurement of atom resolvability in cryo-EM maps with Q-scores. Nat. Methods 17, 328–334 (2020). 10.1038/s41592-020-0731-1.

[38] Steinegger, M. & Söding, J. MMseqs2 enables sensitive protein sequence searching for the analysis of massive data sets. Nat. Biotechnol. 35, 1026–1028 (2017). 10.1038/nbt.3988.

[39] Zhang, C., Shine, M., Pyle, A. M. & Zhang, Y. US-align: universal structure alignments of proteins, nucleic acids, and macromolecular complexes. Nat. Methods 19, 1109–1115 (2022). 10.1038/s41592-022-01585-1.

[40] Basu, S. & Wallner, B. DockQ: a quality measure for protein-protein docking models. PLoS ONE 11, e0161879 (2016). 10.1371/journal.pone.0161879.

[41] Mirabello, C. & Wallner, B. DockQ v2: improved automatic quality measure for protein multimers, nucleic acids, and small molecules. Bioinformatics 40, btae586 (2024). 10.1093/bioinformatics/btae586.

[42] Mariani, V., Biasini, M., Barbato, A. & Schwede, T. lDDT: a local superposition-free score for comparing protein structures and models using distance difference tests. Bioinformatics 29, 2722–2728 (2013). 10.1093/bioinformatics/btt473.

[43] Williams, C. J. et al. MolProbity: more and better reference data for improved all-atom structure validation. Protein Sci. 27, 293–315 (2018). 10.1002/pro.3330.

[44] Vagin, A. A. et al. REFMAC5 dictionary: organization of prior chemical knowledge and guidelines for its use. Acta Crystallogr. D Biol. Crystallogr. 60, 2184–2195 (2004). 10.1107/S0907444904023510.

[45] Robin, X. et al. Assessment of protein-ligand complexes in CASP15. Proteins 91, 1811–1821 (2023). 10.1002/prot.26601.

[46] Biasini, M. et al. OpenStructure: an integrated software framework for computational structural biology. Acta Crystallogr. D Biol. Crystallogr. 69, 701–709 (2013). 10.1107/S0907444913007051.

